# Reliability of Theia3D-derived kinematics within and between four non-laboratory locations

**DOI:** 10.64898/2026.12.14.773919

**Authors:** Eleanor M. Sandelands, Anna S. Macdonald, Mark A. Robinson, Henrike Greaves, Rebecca Walker, Karl C. Gibbon, Richard J. Foster

## Abstract

Markerless motion capture enables biomechanical assessment outside dedicated laboratories, but comparisons across locations require an understanding of measurement repeatability in different settings. This study evaluated intra-location (within-location) and inter-location (between-location) variability in Theia3D-derived kinematics across four non-laboratory locations during walking, running, countermovement jumping and sit-to-stand (STS). Seven healthy participants completed ten trials of each task at each location using sixteen time-synchronised cameras and a largely standardised collection protocol. Intra-location variability (σ_intra-loc_), inter-location variability (σ_inter-loc_) and variability ratios were evaluated for trunk, pelvis and lower-limb kinematics. Variability ratios were calculated at each time-normalised point by dividing σ_inter-loc_ by the corresponding location-specific σ_intra-loc_, then averaged across the analysed movement. Mean σ_intra-loc_ ranged from 1.25° to 2.21° across tasks, with walking exhibiting the lowest value. Mean σ_inter-loc_ was greater across tasks, ranging from 2.39° during walking to 3.68° during STS. The highest individual σ_inter-loc_ values occurred during STS for sagittal-plane hip motion (6.40°) and transverse-plane knee motion (6.34°). Across the four environments, mean variability ratios, averaged across tasks, joints and components, were 2.06 for the library, 1.71 for the grass field, 2.34 for the sports hall and 1.57 for the tree-covered area. Inter-location variability exceeded intra-location variability despite a largely standardised collection protocol, with the magnitude dependent on movement task and kinematic variable. These findings highlight the importance of accounting for additional inter-location variability and task- and variable-specific differences when comparing Theia3D-derived kinematics across non-laboratory locations.

## Introduction

Three-dimensional marker-based motion capture is an established reference method for kinematic analysis in clinical and sports biomechanics (Das et al., 2023). Traditionally, marker-based motion capture systems have enabled detailed analysis of gait and other functional movements, informing clinical diagnosis, treatment monitoring, and sports performance evaluation. However, despite their reliability, marker-based systems present several well-recognised limitations (Wade et al., 2022a). These systems are resource-intensive, typically require dedicated laboratory spaces, and involve time-consuming participant preparation (Armand et al., 2024). Participants are typically required to wear minimal or tight-fitting clothing, which may affect both comfort and habitual movement patterns. In addition, methodological issues such as marker misplacement, operator variability, soft tissue artefact and differences in modelling approaches can introduce measurement error and reduce inter-lab repeatability (Gorton et al., 2009). These constraints have historically limited motion analysis to controlled laboratory settings, restricting its accessibility and wider application (Song et al., 2023).

Recent advancements in markerless motion capture systems now mitigate several limitations of marker-based approaches. Systems such as Theia3D (Theia Markerless Inc, Kingston, Ontario, Canada) use machine learning algorithms to estimate human pose from multiple synchronised two-dimensional video recordings and reconstruct three-dimensional kinematic models without reflective markers. The markerless approach therefore reduces participant preparation time and avoids errors associated with physical marker placement. Whilst there are limitations to markerless systems too, these approaches also require scientific evaluation.

Previous studies have demonstrated encouraging reliability of markerless motion capture for gait analysis within controlled laboratory environments. For example, Kanko et al. (Kanko, Laende, Selbie, et al., 2021) reported mean inter-trial and inter-session variability of 2.5° and 2.8°, respectively, across lower-limb joint angles, with a mean variability ratio of 1.1. Similarly, Outerleys et al. (Outerleys et al., 2024) reported low inter-session variability in gait kinematics in patients with knee osteoarthritis. Further research demonstrated no meaningful differences in gait variables across different clothing conditions when using markerless motion capture (Augustine et al., 2025). However, evidence remains limited on the reliability of kinematic measurements across different non-laboratory locations and multiple functional tasks.

Evaluating the repeatability of markerless motion capture across different environments is an important step towards enabling large-scale biomechanical data collection outside the laboratory, including community-based assessments and the analysis of sporting movements in real-world settings (McGuirk et al., 2022; Ueno et al., 2026). In real-world settings, factors such as calibration procedures, lighting conditions, camera positioning, background characteristics, and capture volume configuration may vary substantially between locations and may influence tracking performance (D’Souza et al., 2024; Kanko, Laende, Davis, et al., 2021; Wade et al., 2022b). Adequate lighting and clear contrast between the participant and background are thought to support more accurate feature detection by improving visibility of key anatomical landmarks (McGuirk et al., 2022). Establishing intra-location (within-location) and inter-location (between-location) repeatability when camera placement and collection procedures are largely standardised is therefore important for multi-site datasets, comparison between studies and wider clinical, community and sporting applications.

The aim of the present study was therefore to evaluate the intra-location and inter-location repeatability of Theia3D-derived kinematics across four non-laboratory locations during walking, running, countermovement jumps (CMJ), and sit-to-stand (STS). We hypothesised that mean intra-location and inter-location variability would not exceed 5°, using gait reliability benchmarks as a reference (McGinley et al., 2009; Stewart et al., 2023).

## Methods

### Participants

Seven healthy participants over the age of 18 with no neuromuscular or musculoskeletal impairments or injuries participated in this study (3 males, 4 females, 25 ± 5years, 1.71 ± 0.07m, 64.2 ± 10.4kg). All participants provided informed consent before data collection, and ethical approval was granted by the institutional research ethics committee (reference: 24/###/023).

### Protocol

Data was collected across four locations representing different environmental conditions: an indoor library space (Location A), an outdoor tree-covered area (Location B), an indoor sports hall (Location C), and an outdoor grass field (Location D). These locations provided variation in lighting conditions, background characteristics, and uneven surface terrain, factors previously identified as challenging for markerless systems (McGuirk et al., 2022) and are displayed in Figure 1. Each participant completed ten trials of all four movements (walk, run, CMJ, and STS, in that order) at each location, with no more than seven days between successive collections. The indoor library was assessed first, followed by the indoor sports hall, with the two outdoor locations subsequently assessed in an order that varied between participants due to scheduling.

**Figure 1.**
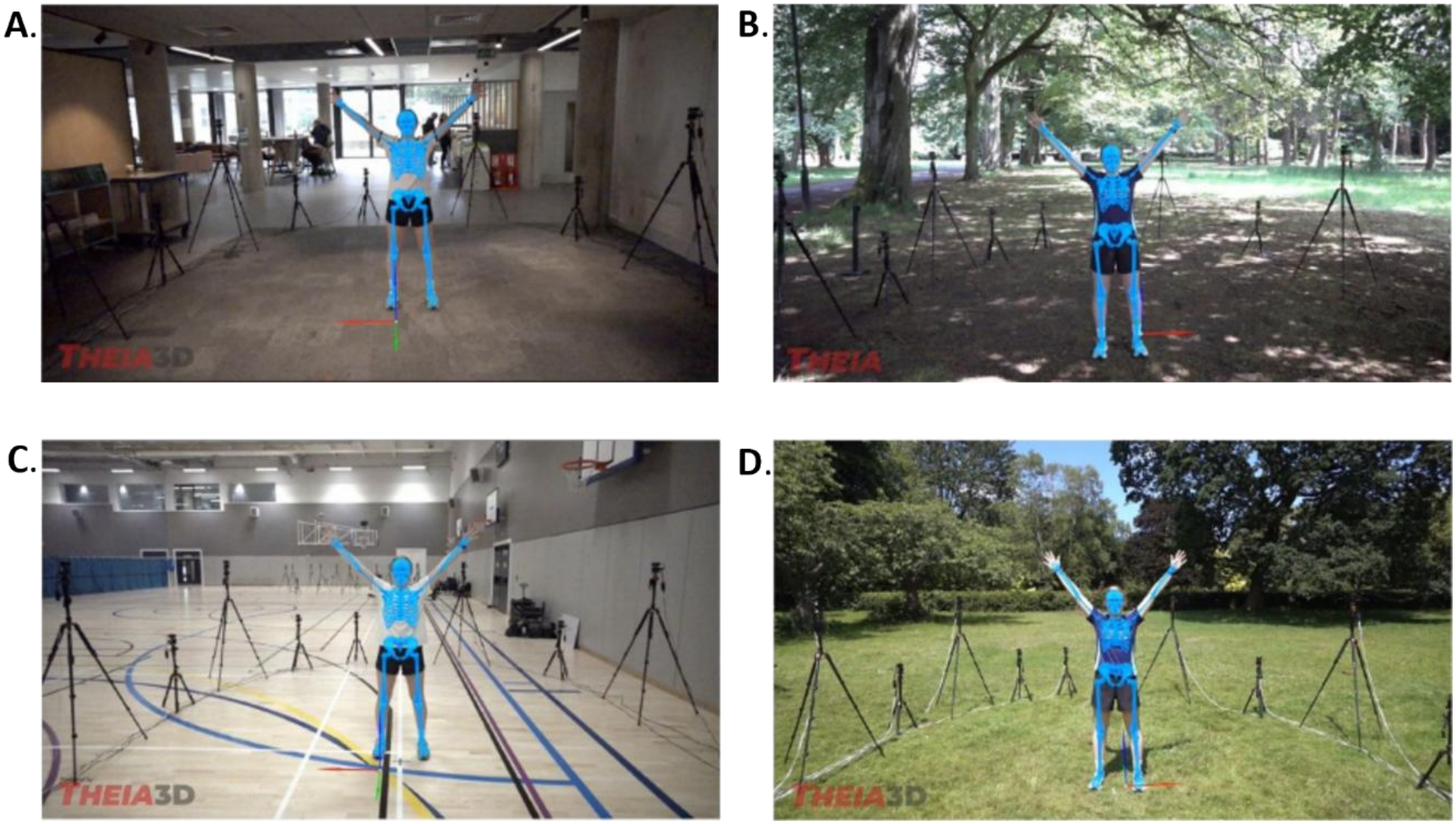
Front-facing camera views illustrating the four data collection environments: (A) indoor library space, (B) outdoor tree-covered area, (C) indoor sports hall, and (D) outdoor grass field.

Video data was captured using sixteen time-synchronised 2D video cameras (DSC-RX0M2G, Sony Corporation, Japan) around a 7 x 5 m oval volume (Figure 2). Camera positions and capture-volume dimensions were maintained across locations. Video was recorded at 120fps, with ISO and shutter speed adjusted where necessary to accommodate lighting conditions. A chessboard comprising 7 x 4 squares (100 x 100 mm each) was used for calibrations. Calibrations were repeated throughout each data collection day and were performed by the same individual at all locations.

**Figure 2.**
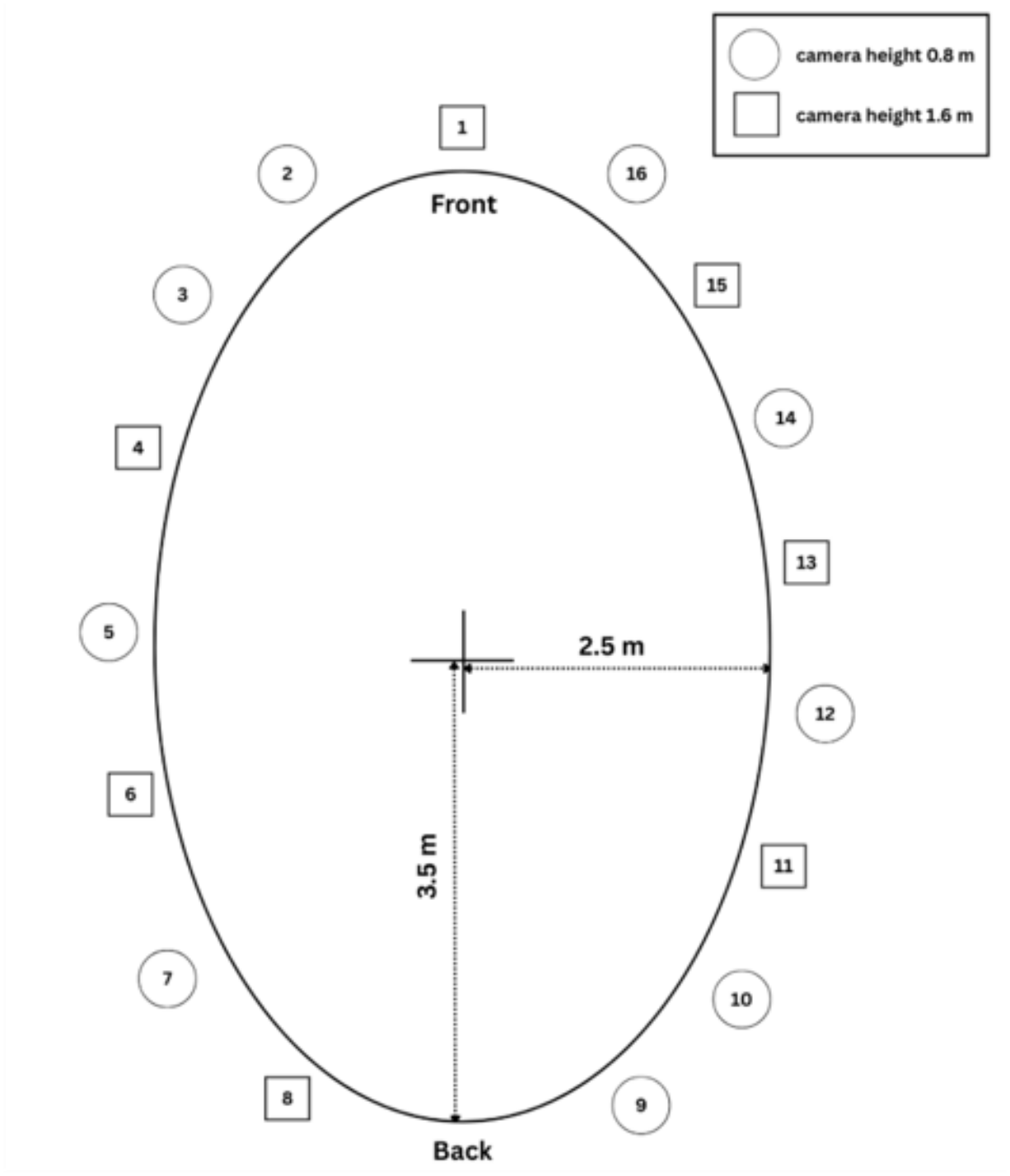
The 7 x 5 m capture volume, showing camera positioning and heights used at every location, the centre cross represents the origin.

Participants wore comfortable sports clothing and trainers. Clothing was not standardised across participants or locations; examples are shown in Figure 3. Walking and running trials consisted of traversing one length of the capture volume at a self-selected pace. STS was performed from the same 16-inch box for all participants, with arms crossed over the chest to minimise arm contribution, self-selected foot placement and a comfortable, self-selected movement speed. Participants performed maximal-effort CMJs with hands on hips (arms akimbo) and a self-selected countermovement depth. Both STS and CMJ were performed in the centre of the capture volume, with these instructions maintained across locations.

**Figure 3.**
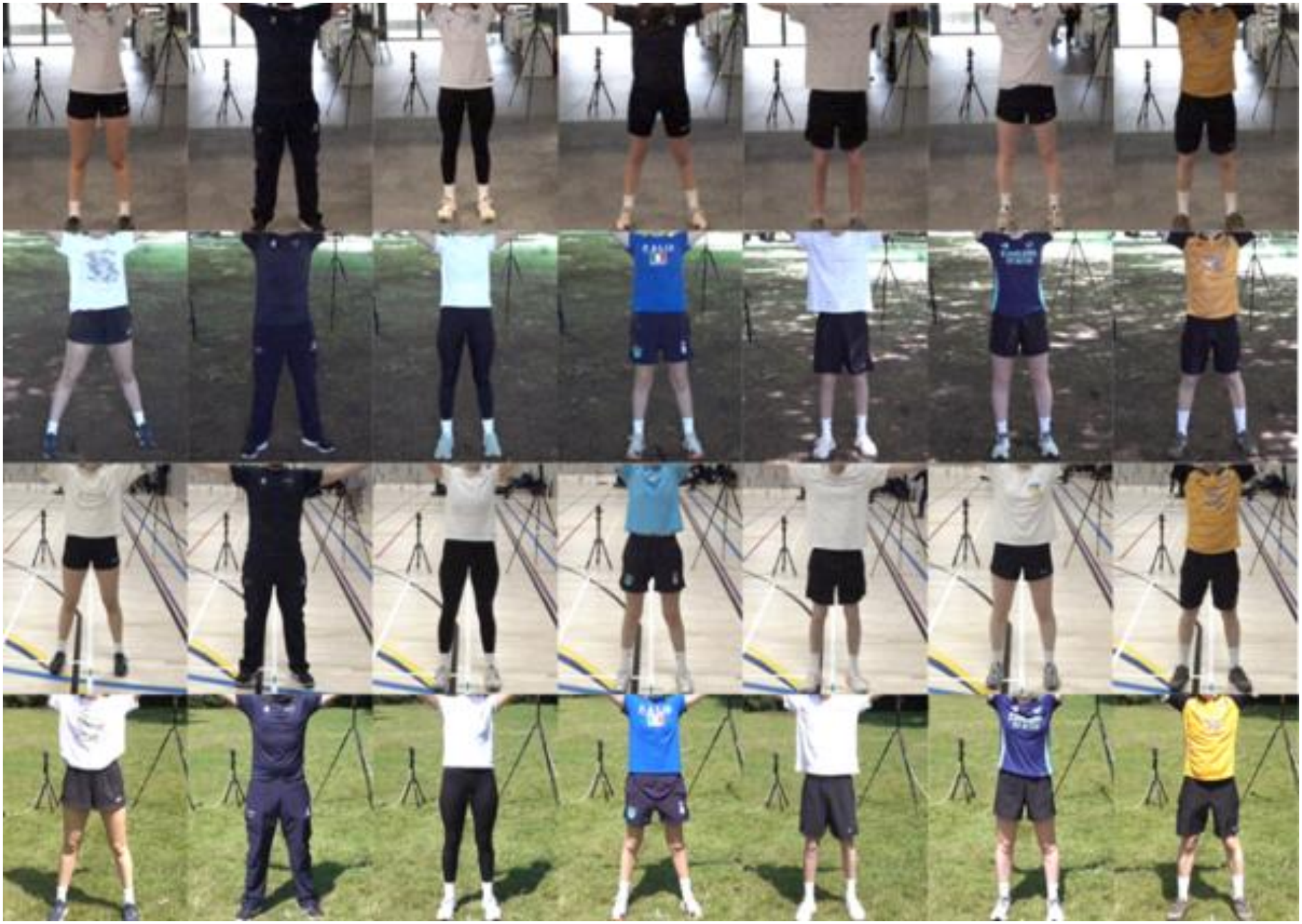
Participant clothing in each location. Each row represents a location, and each column represents a participant. First row: A. Indoor Library Space, second row: B. Outdoor Tree-covered area, third row: C. Indoor sports hall, forth row: D. Outdoor grass field

### Data analysis

Chessboard calibrations were processed in Theia3D (v2024.1.17, Theia Markerless Inc, Kingston, Ontario, Canada) and assigned to specific movement trials. Video data were also processed in the same version of Theia3D to generate the default full-body model with six degrees of freedom at the pelvis and three rotational degrees of freedom at the trunk, hip, knee and ankle. Unfiltered Theia3D data specific to location, task, joint, and plane, was imported to Visual3D (v2025.7.2, HAS-Motion, USA) for analysis. Kinematics were generated based on the rotation matrices and then filtered with a second order recursive low-pass Butterworth filter at 10 Hz to reduce high-frequency noise and minimise error amplification during subsequent calculations. The filtered data was then exported to MATLAB (v2024a[x64], MathWorks Inc, Massachusetts, USA) for statistical analysis.

For walking, one right-sided gait cycle was analysed per trial between successive right initial contacts, identified from successive peaks in left hip extension (De Asha et al., 2012). For running, one right-sided gait cycle near the centre of the capture volume was selected per trial, with its boundaries identified from alternate local minima in vertical COM velocity, excluding the intervening minimum associated with the left limb. For CMJ, the analysed interval began at the first downward crossing of −0.2 m/s in vertical COM velocity and ended at the global minimum in vertical COM velocity after onset. For STS, onset and offset were defined as the first upward and downward crossings of 0.05 m/s in anterior–posterior COM velocity, respectively.

### Statistical analysis

Variability was quantified using the framework described by Schwartz et al. (Schwartz et al., 2004), adapted to comparisons within and between locations. For each task, joint and plane, intra-location deviations were calculated by subtracting each participant’s location-specific mean waveform from their individual trial waveforms. These deviations were pooled across participants within each location, and their standard deviation was calculated at each of the 101 time-normalised points to obtain intra-location variability (σintra-loc). Inter-location deviations were calculated by subtracting each participant’s mean waveform across all locations from their individual trial waveforms. These deviations were pooled across participants and locations to obtain inter-location variability (σinter-loc), which includes trial-to-trial variability and variation across locations. Both measures were retained as time series and averaged across the analysed movement interval for summary reporting. Variability estimates were interpreted with reference to gait reliability benchmarks of <2° as acceptable and 2–5° as reasonable (McGinley et al., 2009). These benchmarks provided context rather than task-specific acceptance criteria.

For each location, task, joint and plane, variability ratios were calculated at each time-normalised point by dividing σinter-loc by the corresponding location-specific σintra-loc, then averaged across the analysed movement interval. Broader summaries were calculated by averaging across tasks, joints and planes. As σinter-loc already contains the same trial to trial variation that σintra-loc measures a ratio close to 1 implies little additional between-location variation. Ratios >1 indicate greater inter-location than intra-location variability. Ratios describe the relative magnitude of these measures rather than an acceptance threshold and were therefore interpreted alongside the σintra-loc and σinter-loc.

## Results

### 3.1 Intra-location variability

Mean intra-location variability (σintra-loc) differed between environments, ranging from 1.66° to 1.97° across all joints, planes and movement tasks. The outdoor grass field (location D) exhibited the highest mean σintra-loc (1.97°), followed by the outdoor tree-covered area (location B; 1.95°), whereas the indoor sports hall (location C) exhibited the lowest (1.66°).

Across tasks, walking exhibited the lowest mean σintra-loc of 1.25°, compared with values ranging from 1.91° to 2.21° for CMJ, running and STS. During walking, the indoor sports hall (location C) exhibited the lowest mean σintra-loc (0.93°), whereas the outdoor tree-covered (location B) area exhibited the highest (1.64°). The outdoor grass field (location D) exhibited the highest mean σintra-loc during CMJ (2.03°), running (2.13°), and STS (2.32°). At the individual kinematic variable level, the highest mean σintra-loc was observed for sagittal-plane knee motion during STS at the outdoor grass field (location D; 5.03°). Figures 4 and 5 illustrate σintra-loc across the movement cycle for walking and CMJ, respectively. Corresponding results for running and STS are provided in the supplementary materials.

**Figure 4.**
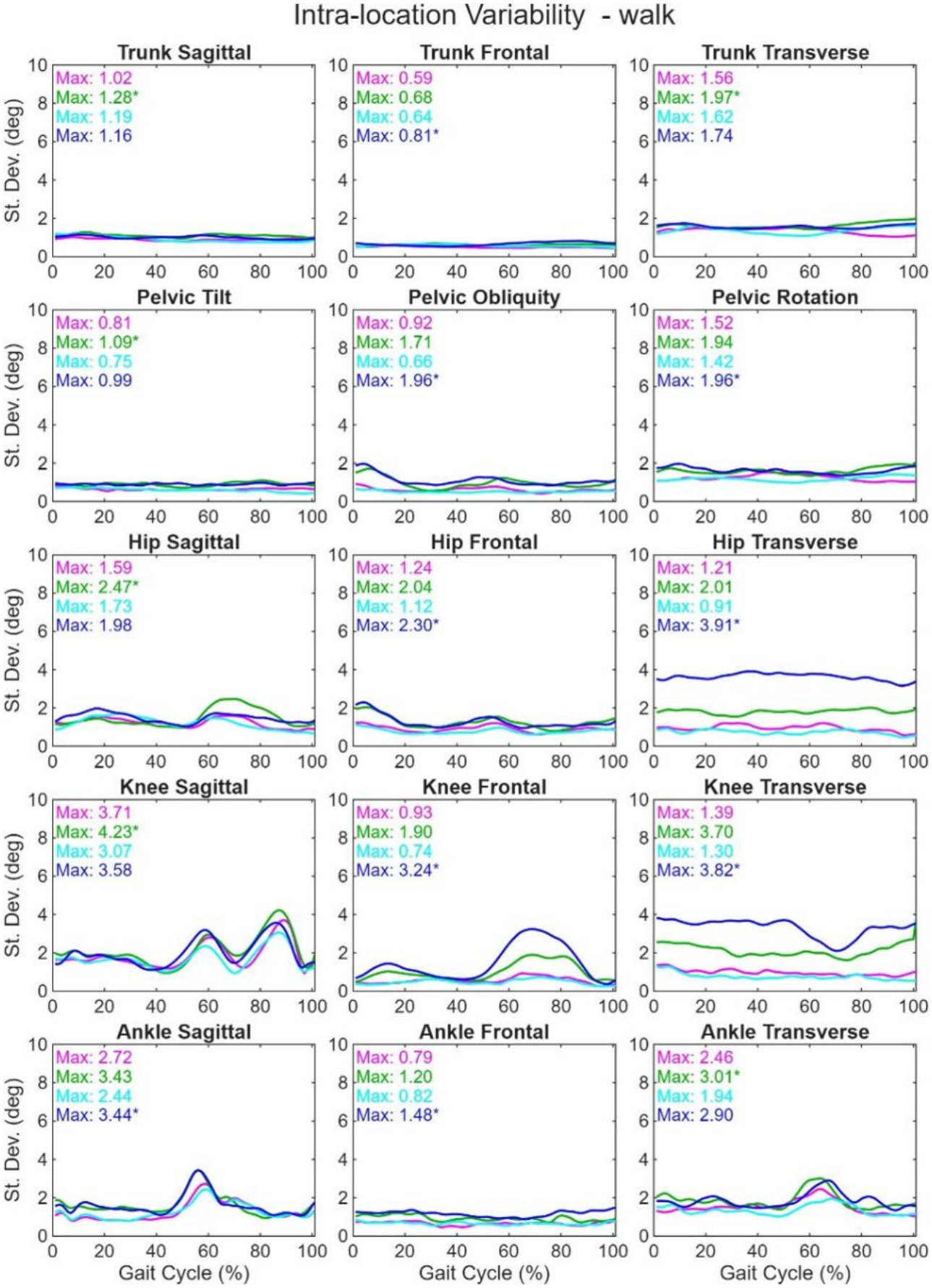
Intra-location variability (σintra-loc) in trunk, pelvis, hip, knee and ankle during walking at each location. Variability is shown across the time-normalised right-sided gait cycle for the library (pink), tree-covered area (blue), sports hall (cyan) and grass field (green). An asterisk (*) identifies the location with the highest variability in each panel and does not indicate statistical significance.

**Figure 5.**
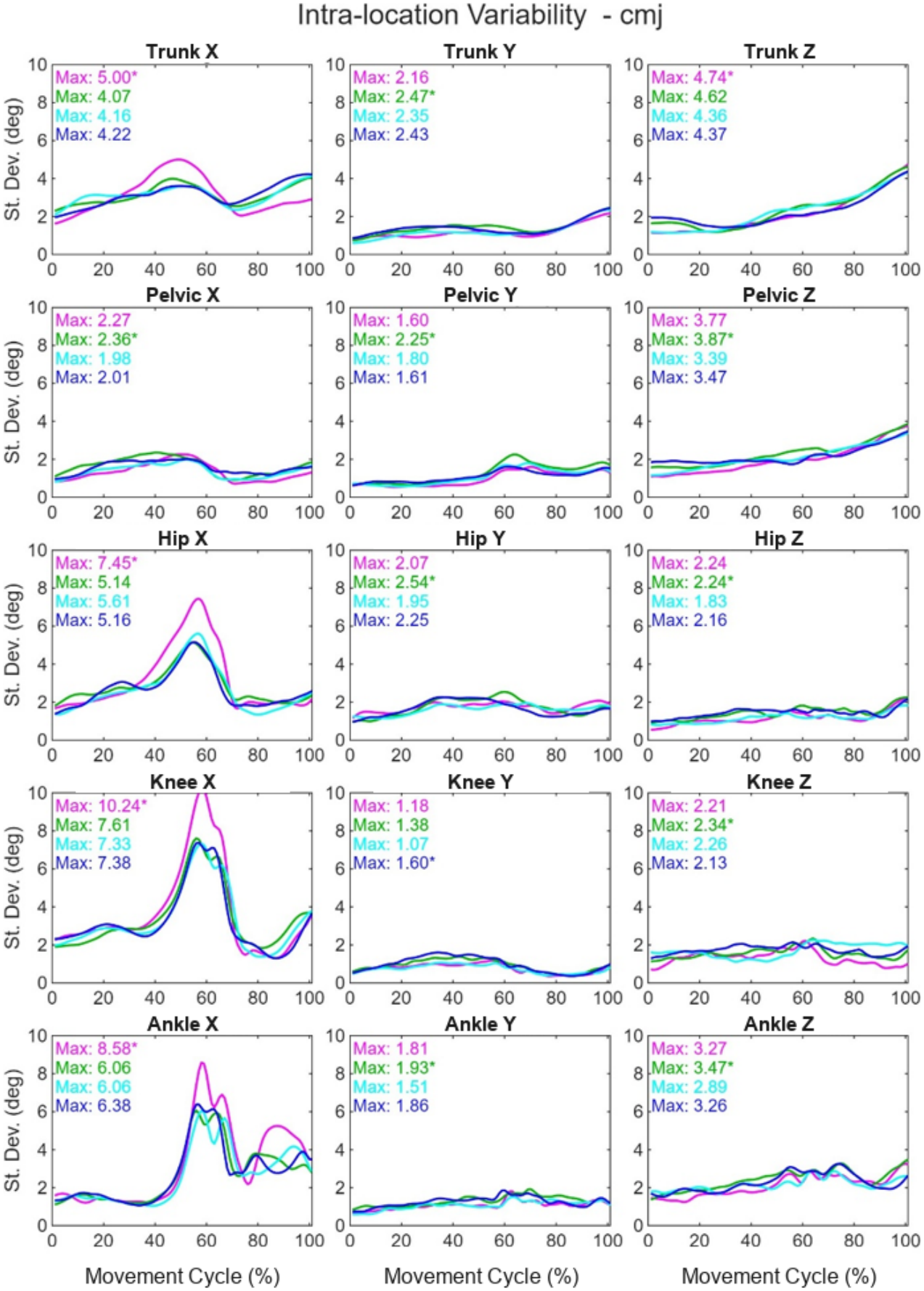
Intra-location variability (σintra-loc) in trunk, pelvis, hip, knee and ankle during CMJ at each location. Variability is shown across the time-normalised right-sided gait cycle for the library (pink), tree-covered area (blue), sports hall (cyan) and grass field (green). Annotations report the maximum variability for each location. An asterisk (*) identifies the location with the highest variability in each panel and does not indicate statistical significance.

### 3.2 Inter-location variability

Mean inter-location variability (σinter-loc) exceeded mean intra-location variability for each movement task, with σinter-loc task means ranging from 2.39° to 3.68°, compared with 1.25° to 2.21° for σintra-loc. STS exhibited the highest mean σinter-loc (3.68°), whereas walking exhibited the lowest (2.39°). Across anatomical planes, the sagittal plane exhibited the highest mean σinter-loc (3.80°), followed by the transverse (3.34°) and frontal (2.03°) planes. The highest mean σinter-loc across individual kinematic variables was observed for sagittal-plane hip motion during STS (6.40°), followed by transverse-plane knee motion during STS (6.34°). The lowest mean σinter-loc was observed for pelvic obliquity during STS (1.25°). Figures 6 and 7 illustrate inter-location variability across the movement cycle for walking and CMJ, respectively. Corresponding results for running and STS are provided in the supplementary materials.

**Figure 6.**
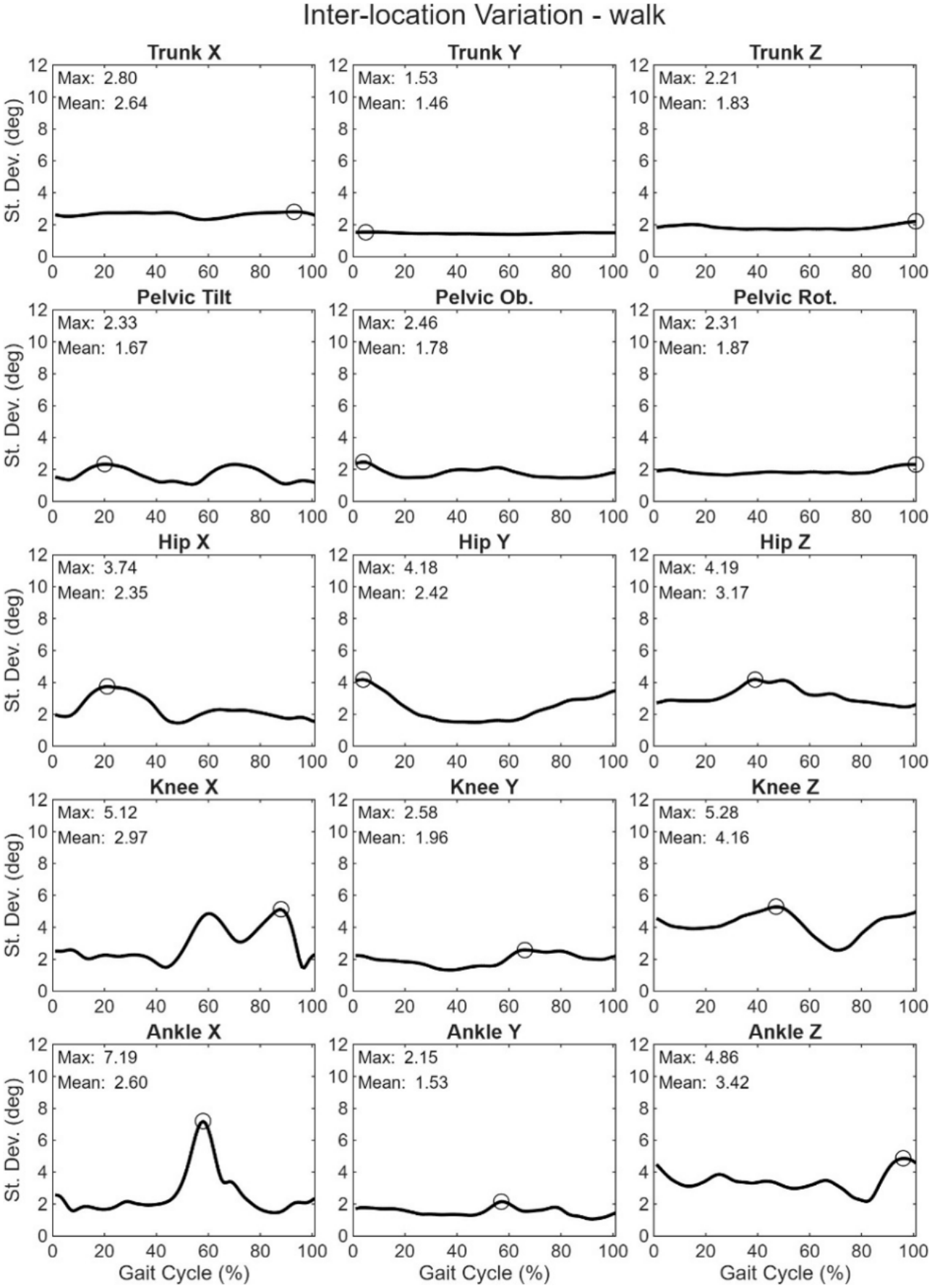
Inter-location variability (σinter-loc) in trunk, pelvis, hip, knee and ankle during walking. Curves show variability across the time-normalised right-sided gait cycle, and annotations report the mean and maximum variability for each outcome. Circles mark the maximum inter-location variability on each waveform.

**Figure 7.**
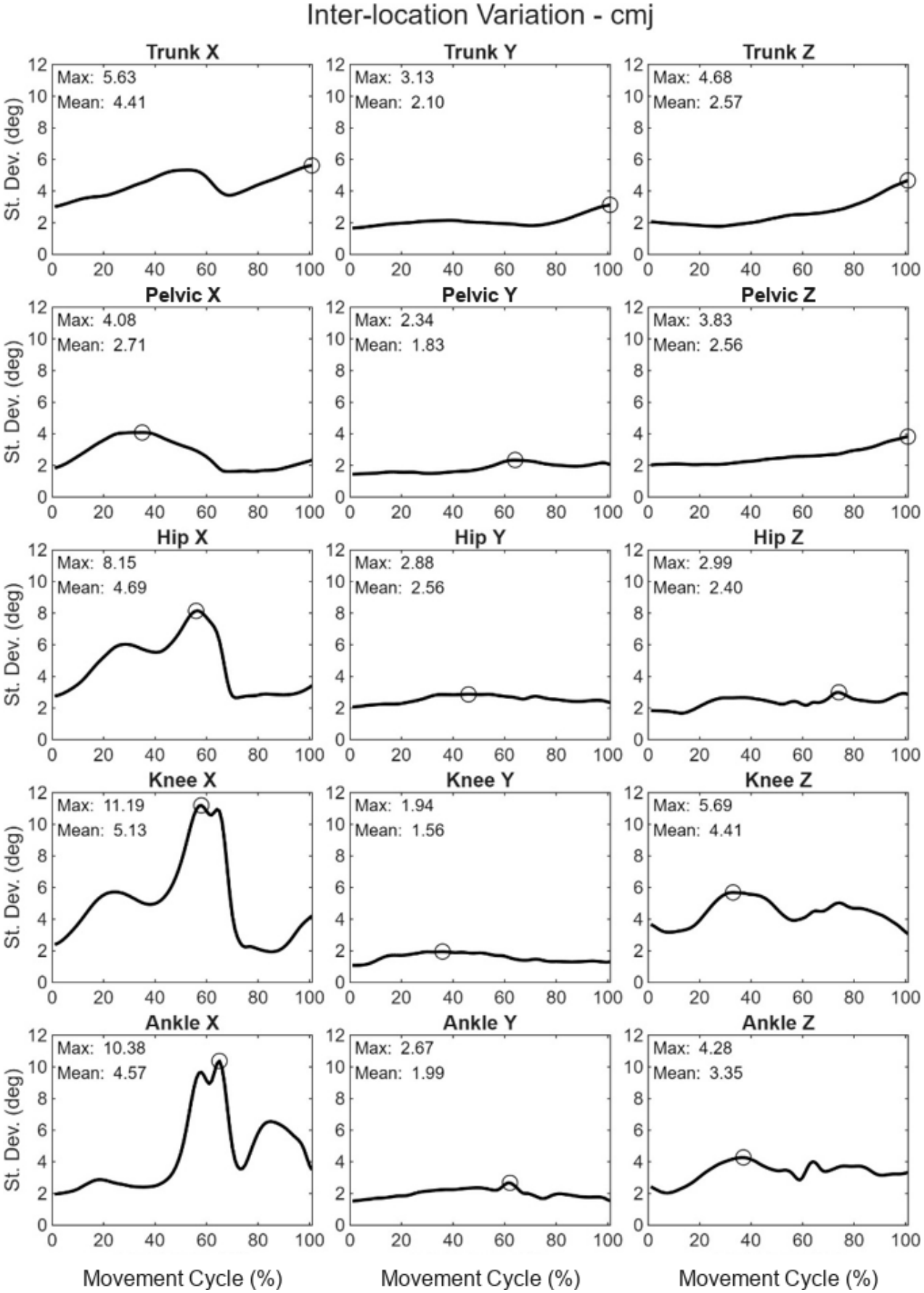
Inter-location variability (σinter-loc) in trunk, pelvis, hip, knee and ankle during CMJ. Curves show variability across the time-normalised right-sided gait cycle, and annotations report the mean and maximum variability for each outcome. Circles mark the maximum inter-location variability on each waveform.

**Figure 8.**
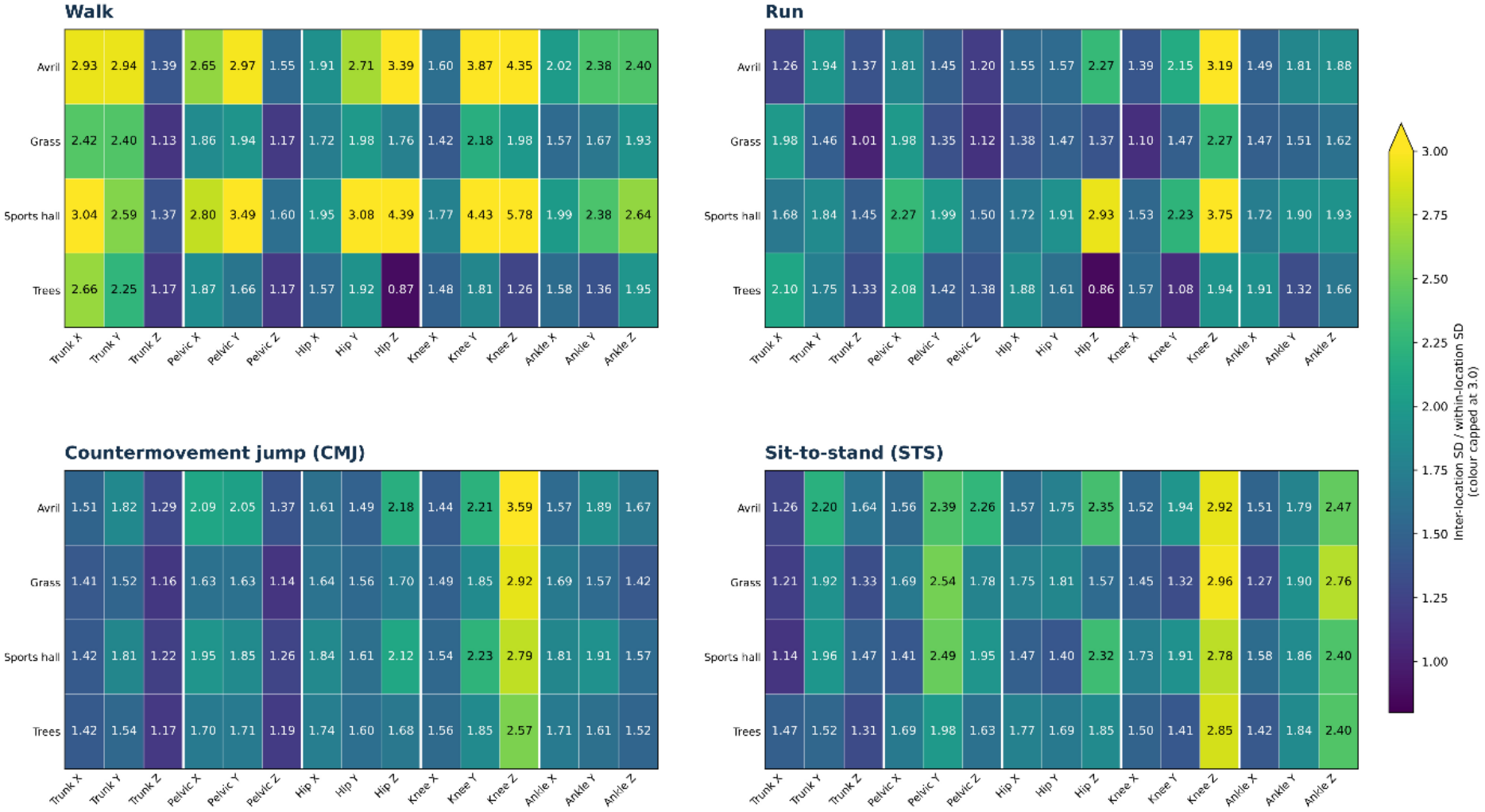
Mean variability ratios for each location, task, joint and plane. Value > 1 indicate greater inter-location than location specific intra-location variability.

### 3.3 Variability ratios

Mean variability ratios, averaged across tasks, joints and planes, were 2.06 for the library, 1.71 for the grass field, 2.34 for the sports hall and 1.57 for the tree-covered area. Across the 240 locations x movement task x joint x plane combinations, 12 (5.0%) exhibited variability ratios ≥3.0, with only one exceeding 5.0. Most ratios ranged between 1.0 and 2.5.

Mean variability ratios were relatively consistent between tasks, ranging from 1.72 for running to 2.23 for walking (CMJ: 1.73; STS: 1.84). The transverse (1.97) and frontal (1.95) planes exhibited higher mean ratios than the sagittal plane (1.72). The highest individual variability ratio was observed for transverse plane knee rotation during walking at the indoor sports hall (location C; 5.78). High ratios were also observed for transverse plane knee rotation during walking at location A (4.35) and transverse-plane hip rotation during walking at location C (4.39). Two variability ratios were below 1.0, both for transverse-plane hip rotation at the outdoor tree-covered area (location B) during walking (0.87) and running (0.86), indicating that intra-location variability exceeded inter-location variability for these combinations.

## Discussion

The purpose of this study was to evaluate the repeatability of Theia3D-derived kinematics across multiple non-laboratory locations during different functional movement tasks. Mean inter-location variability exceeded mean intra-location variability for each movement task, although the magnitude of this difference varied by task and kinematic variable. Mean inter-location variability ranged from 2.39° to 3.68° across tasks, with 5% of location by task by joint by plane combinations exhibiting variability ratios ≥3.0. These findings indicate that repeated assessments across different locations are associated with greater kinematic variability than assessments performed within a single location, but that the proportional increase is not uniform across kinematic outcomes. Previous Theia3D repeatability investigations have predominantly examined walking or running under relatively consistent experimental conditions. The present study extends this evidence by examining multiple functional movements across four distinct indoor and outdoor locations, incorporating system relocation and differences in the testing environment while maintaining camera placement and largely standardised collection procedures.

The greater inter-location variability observed in the present study is consistent with previous investigations reporting increased variability between testing sessions and laboratories. Using a similar variability framework, Kanko et al. (Kanko, Laende, Selbie, et al., 2021) reported mean inter-trial and inter-session variability of 2.5° and 2.8°, respectively, during walking, with a variability ratio of 1.1. Outerleys et al. (Outerleys et al., 2024) reported corresponding values of 1.17° and 1.45°, with a ratio of approximately 1.25. The present inter-location walking variability (2.39°) was within the range of these previously reported estimates, whereas its higher mean variability ratio (2.23) indicates a greater proportional increase relative to intra-location variability. This difference may reflect both the cross-location testing conditions and differences in study populations and protocols. In marker-based motion capture, Kaufman et al. (Kaufman et al., 2016) reported median inter-laboratory variability of 2.38°, while Gorton et al. (Gorton et al., 2009) demonstrated reductions in inter-laboratory variability following the introduction of standardised assessment procedures. These studies suggest that variability across different testing locations is a broader methodological consideration in three-dimensional motion analysis, rather than one specific to markerless systems. Although markerless motion capture removes the requirement for physical marker placement, changes in system configuration, visual conditions and task execution may still contribute to variability between locations. The findings therefore support the importance of consistent measurement procedures when collecting kinematic data across different environments.

The observed location-specific differences have practical implications for multi-location assessments. The indoor sports hall exhibited the lowest mean intra-location variability (1.66°), whereas the outdoor grass field and tree-covered area exhibited higher values (1.97° and 1.95°, respectively). The grass field also demonstrated the highest intra-location variability during CMJ, running and STS. These differences may reflect variations in movement execution associated with surface characteristics, alongside potential influences of lighting, background appearance and clothing on markerless pose estimation. Previous multi-laboratory investigations have highlighted the importance of standardised testing procedures (Gorton et al., 2009; Kaufman et al., 2016), which remain relevant when using markerless systems across different environments. Although the influence of individual environmental characteristics was not independently evaluated, the findings support the feasibility of collecting kinematic data across different locations using a consistent markerless approach. However, the additional inter-location variability should be considered when comparing or combining measurements across sites, particularly in larger-scale studies and longitudinal assessments.

The differences between movement tasks and kinematic variables provide further insight into the variability associated with testing across locations. Walking exhibited the lowest intra- and inter-location variability, whereas STS demonstrated the greatest inter-location variability, particularly for sagittal-plane hip motion (6.40°). Horsak et al. (Horsak et al., 2024), using OpenCap, similarly reported greater test–retest variability during STS than walking, suggesting that task characteristics may contribute to differences in repeatability. In the present study, although the same box and arm-position instructions were used, self-selected foot placement and movement speed may have contributed to variability in STS kinematics. CMJ and running exhibited similar mean variability ratios (1.73 and 1.72, respectively). Xu et al. (Xu et al., 2025) demonstrated that inter-session reliability using Theia3D varies between joints during dynamic return-to-sport screening tasks, including CMJ, while Moran et al. (Moran et al., 2023) reported low inter-session variability during treadmill running under controlled laboratory conditions. Inter-location variability in the present study was greatest in the sagittal plane (3.80°), followed by the transverse (3.34°) and frontal (2.03°) planes. Greater sagittal-plane variability may partly reflect the larger joint excursions associated with the movements examined, particularly CMJ and STS, consistent with previous reports of task- and plane-dependent variability (Yoma et al., 2025). However, the highest individual variability ratios occurred in transverse-plane hip and knee rotations during walking, despite walking exhibiting the lowest overall variability. Previous markerless research identified greater between-day measurement uncertainty for selected transverse plane knee and ankle outcomes (Riazati et al., 2022), while marker-based investigations reported greater variability in hip and knee rotation (Bramah et al., 2021; Kaufman et al., 2016; McGinley et al., 2009). Kaufman et al. (Kaufman et al., 2016) also identified greater inter-laboratory variability in selected sagittal plane kinematics, indicating that these differences are not exclusive to transverse plane rotations. Although markerless motion capture eliminates physical marker-placement variability, estimates of joint rotations remain dependent on anatomical landmark prediction and segment orientation. Importantly, the greater ratios observed here partly reflect low intra-location variability rather than necessarily large inter-location angular differences, highlighting the importance of considering individual kinematic variables and their underlying variability estimates.

Several limitations should be considered when interpreting these findings. The study included seven healthy adults assessed across four locations, limiting generalisability to other populations and settings. Each location was assessed in a separate session, so inter-location estimates also include between-day variation. Furthermore, the observed variability reflects both natural differences in movement execution and potential measurement-related variation, particularly for functional movements where movement strategy may vary between trials and locations. Although camera placement and task instructions were maintained, exposure settings were adjusted where necessary and clothing was not identical across visits, potentially contributing to the observed variability. The findings are also specific to the Theia3D software version (v2024.1.17) and 16-camera configuration used in this study. Previous research has demonstrated differences in kinematic outputs between Theia3D software versions and camera configurations (Kearney et al., 2026; Walker et al., 2026), although their implications for inter-location repeatability remain unclear. The analysis also focused on waveform-based variability rather than the standard error of measurement or minimal detectable change for discrete kinematic outcomes. As highlighted by McGinley et al. (McGinley et al., 2009), the interpretation of measurement variability depends on its intended application, while Xu et al. (Xu et al., 2025) demonstrated that relatively low measurement error does not necessarily translate into minimal detectable changes sufficiently small for monitoring expected intervention effects. Consequently, the present findings provide evidence of repeatability across the conditions examined but do not establish thresholds for detecting meaningful changes in individual clinical or performance-related outcomes.

## Conclusion

Overall, the present study found that mean inter-location variability in Theia3D-derived kinematics exceeded mean intra-location variability across movement tasks, with walking exhibiting the lowest inter-location variability and STS the highest. The magnitude of variability also differed between kinematic variables and anatomical planes, with elevated variability ratios for selected transverse-plane hip and knee rotations. These findings extend previous repeatability research by evaluating multiple functional movements across four non-laboratory locations using a largely standardised collection protocol. When comparing kinematic data collected across different environments, additional inter-location variability should therefore be considered alongside task- and variable-specific difference.

## Declaration of interest statement

ASM, EMS, RW, KCG and RJF are currently funded by Theia Markerless Inc. for a separate project based at Liverpool John Moores University. This project was not funded by Theia Markerless Inc. No other personnel or resources from Theia Markerless Inc. were involved in the generation or interpretation of these data or manuscript. No other authors have conflicts to disclose.

## Supplementary Material

**Supplementary Figure 1.**
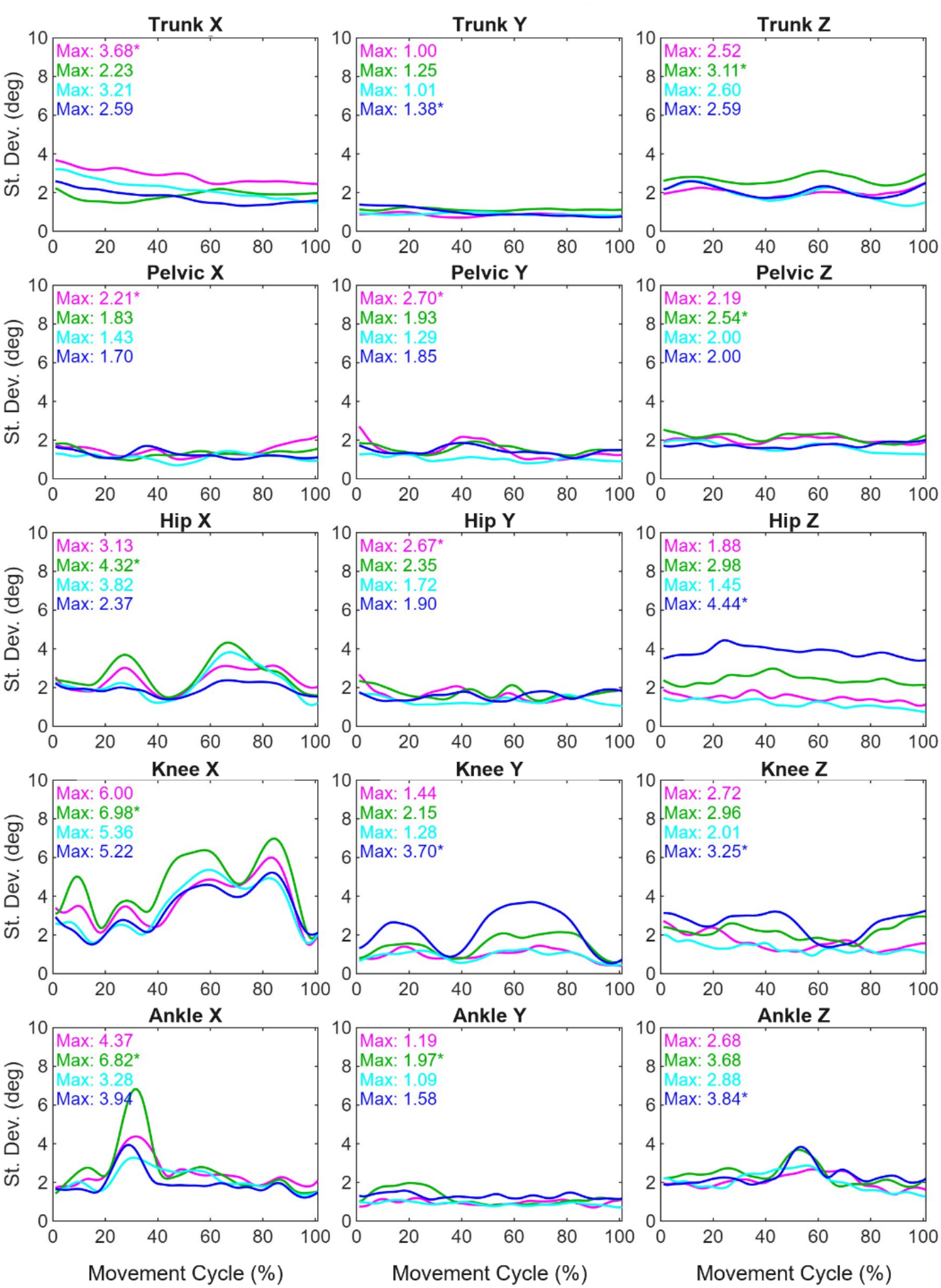
Intra-location variability (σintra-loc) in trunk, pelvis, hip, knee and ankle during running at each location. Variability is shown across the time-normalised right-sided gait cycle for the library (pink), tree-covered area (blue), sports hall (cyan) and grass field (green). An asterisk (*) identifies the location with the highest variability in each panel and does not indicate statistical significance.

**Supplementary Figure 2.**
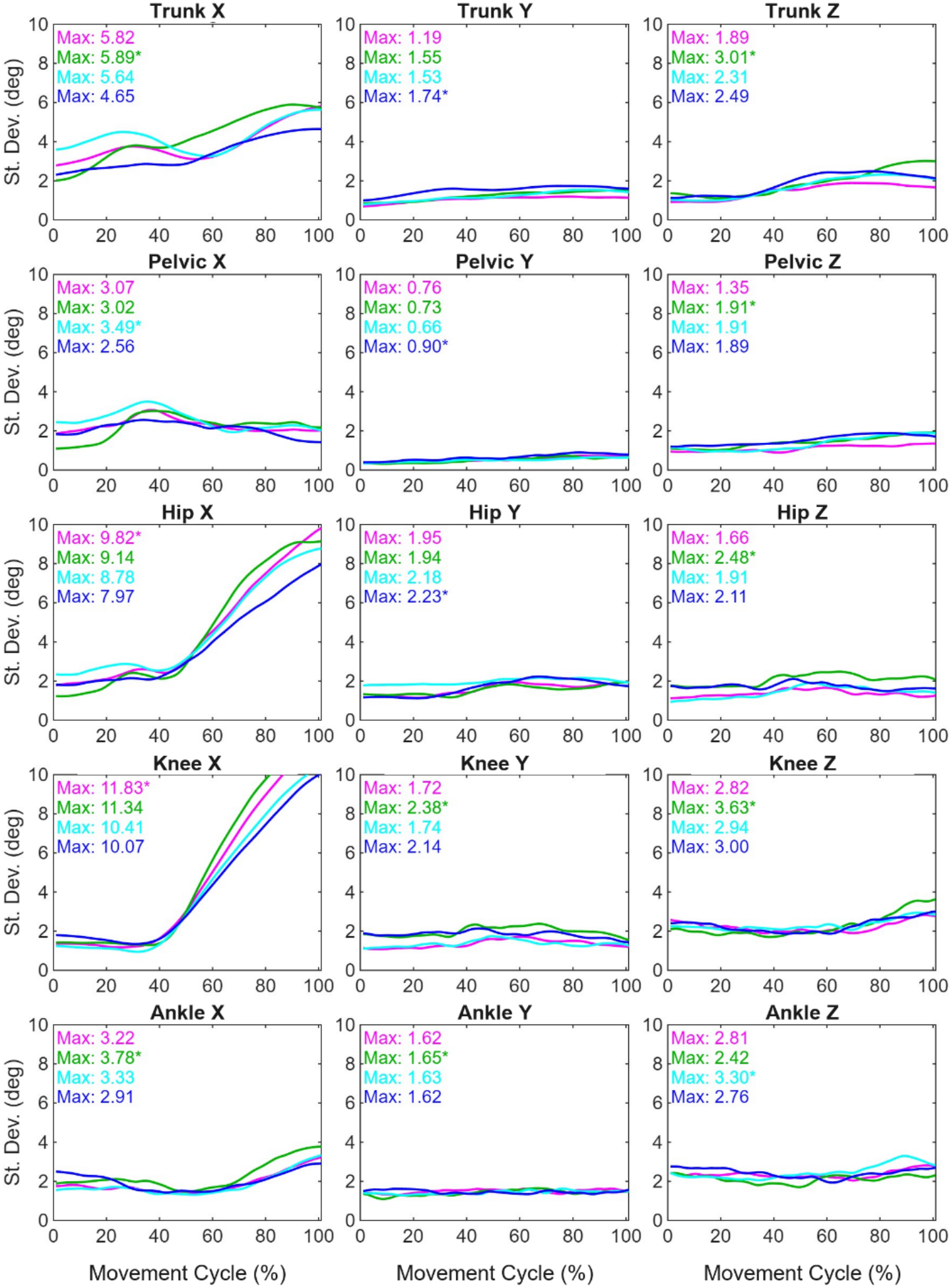
Intra-location variability (σintra-loc) in trunk, pelvis, hip, knee and ankle during STS at each location. Variability is shown across the time-normalised STS movement for the library (pink), tree-covered area (blue), sports hall (cyan) and grass field (green). Annotations report the maximum variability for each location. An asterisk (*) identifies the location with the highest variability in each panel and does not indicate statistical significance.

**Supplementary Figure 3.**
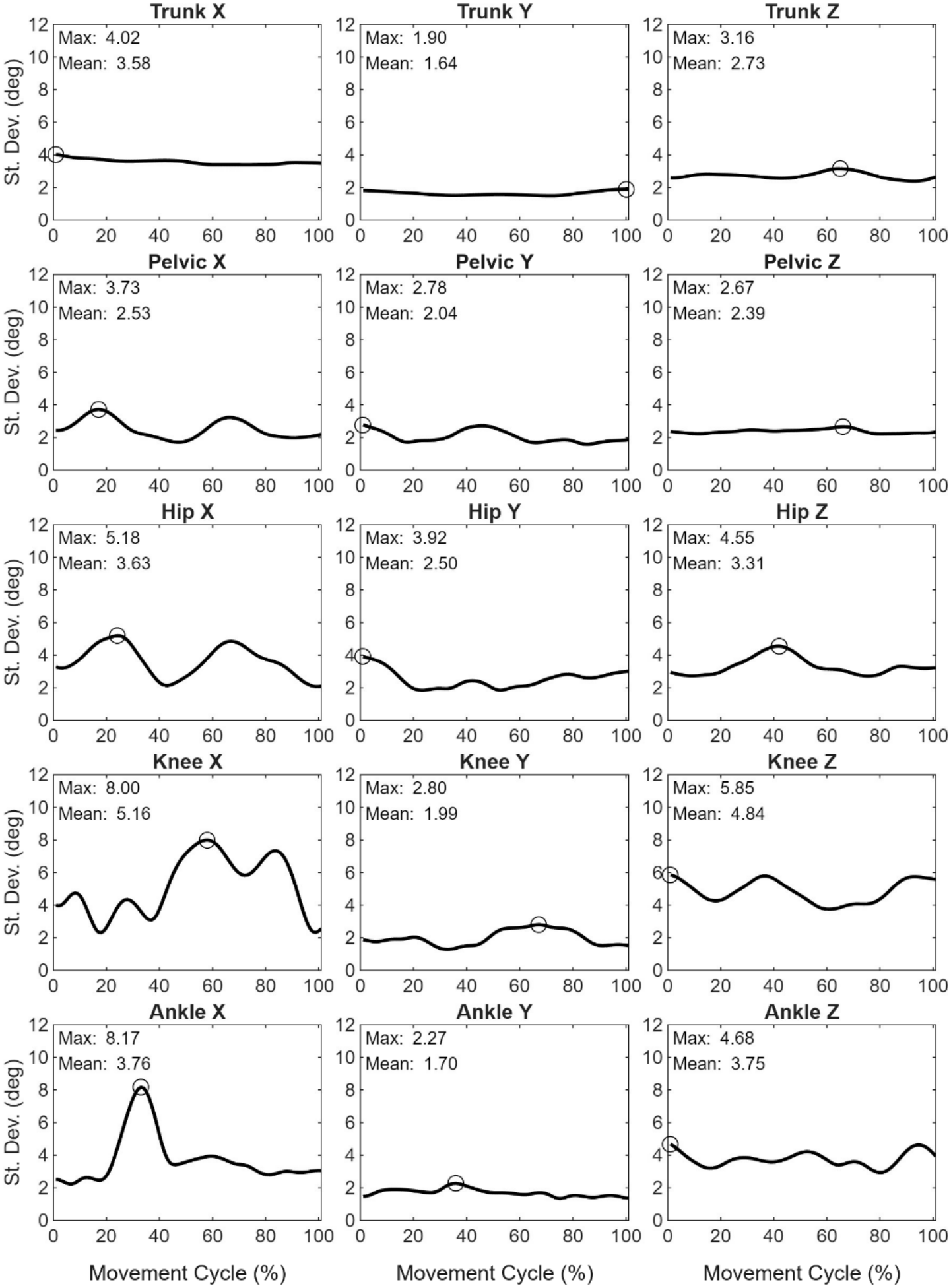
Inter-location variability (σinter-loc) in trunk, pelvis, hip, knee and ankle during running. Curves show variability across the time-normalised right-sided gait cycle, and annotations report the mean and maximum variability for each outcome. Circles mark the maximum inter-location variability on each waveform.

**Supplementary Figure 4.**
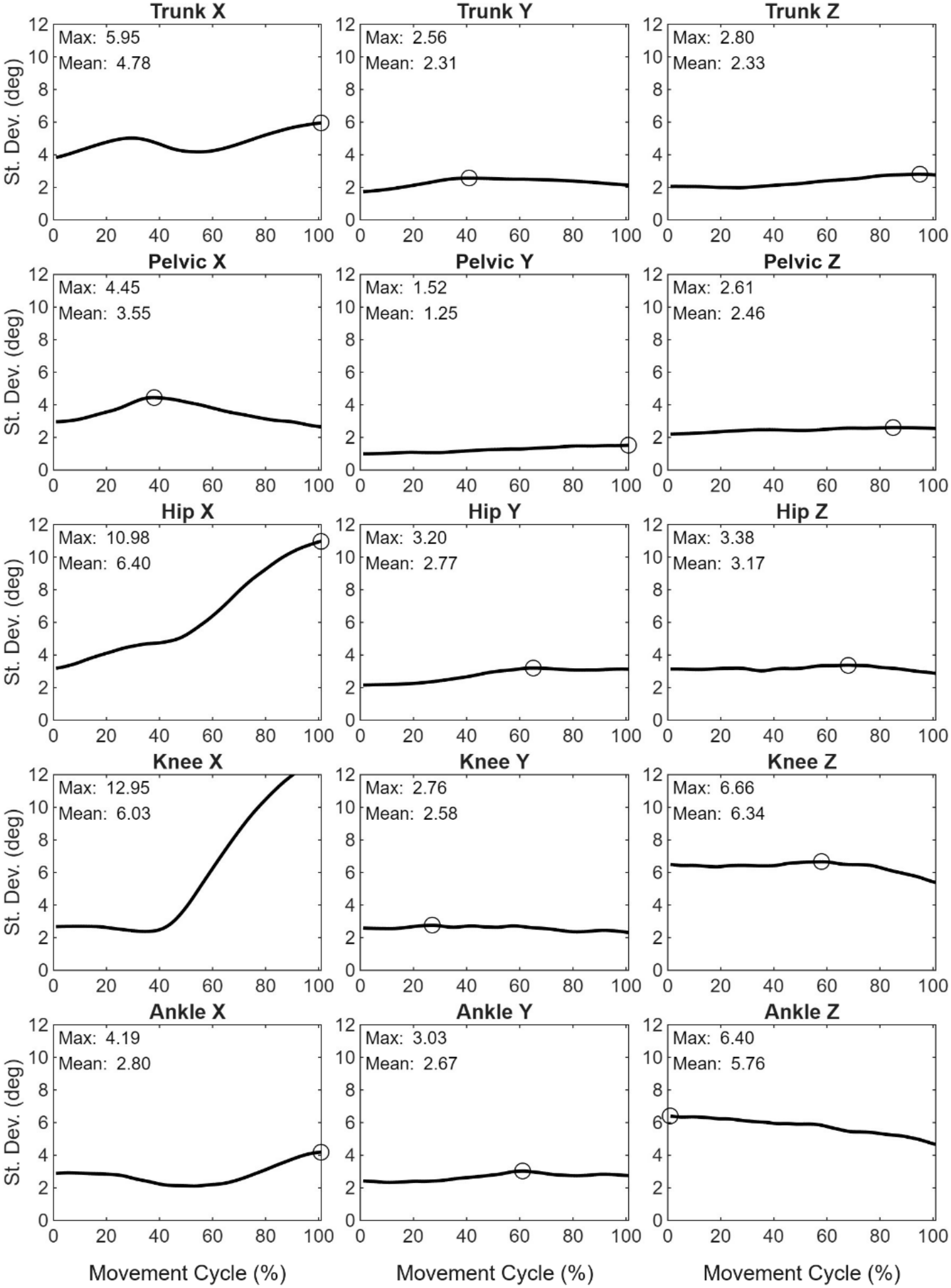
Inter-location variability (σinter-loc) in trunk, pelvis, hip, knee and ankle during STS. Curves show variability across the time-normalised STS movement, and annotations report the mean and maximum variability for each outcome. Circles mark the maximum inter-location variability on each waveform.

## Notes

### Competing Interest Statement

EMS, ASM, RW, KCG and RJF are currently funded by Theia Markerless Inc. for a separate project based at Liverpool John Moores University. This project was not funded by Theia Markerless Inc. No other personnel or resources from Theia Markerless Inc. were involved in the generation or interpretation of these data or manuscript. No other authors have conflicts to disclose.

